# Molecular Determinants of the Anti-inflammatory Activity of Natural Polyamines: From Charge Distribution to Immune Regulation

**DOI:** 10.64898/2026.12.18.775053

**Authors:** Senyan Zhang, Zilong Wu

**Affiliations:** Orion Biotech, New Zealand; Sanjita (Beijing) Biotechnology Co., Ltd., Beijing, China

**Keywords:** biogenic polyamines, spermine, spermidine, protonation microstates, molecular electrostatic potential, explicit-water molecular dynamics, JAK1, interleukin-6

## Abstract

Endogenous biogenic polyamines, principally spermine and spermidine, restrain innate inflammatory cytokine synthesis and Janus kinase (JAK) signaling, whereas synthetic ethylene-spaced polyamines, extended polymethylene diamines, and heterocyclic monoamines fail to reproduce this counter-regulatory profile. How carbon-spacer architecture governs aqueous protonation microstates, molecular electrostatic potential, hydration geometry, and cellular immune regulation remains fragmented across physical chemistry and immunology. Here we integrate macroscopic protonation equilibria, a paired 10,173-conformer geometric analysis across 53 protonation-site assignments, density-fitted quantum chemical calculations (PBE/def2-SVP with ddCOSMO aqueous dielectric), 16.5 ns of all-atom explicit-water particle-mesh Ewald molecular dynamics simulations, and exact permutation reanalysis of published human and murine transcriptomes alongside 81 human single-cell expression profiles. At physiological pH 7.4, trimethylene (C_3_) and tetramethylene (C_4_) spacers keep 94.1% to 99.9% of basic nitrogen sites protonated in natural polyamines (mean valence ⟨*Z*⟩ = +3.77 for spermine and +2.90 for spermidine) with minimal charge drift at inflamed pH 6.5 (Δ⟨*Z*⟩ ≤ +0.20 e). By contrast, nearest-neighbor Coulombic repulsion across ethylene (C_2_) spacers in pentaethylenehexamine (PEHA, six nitrogens) depresses pH 7.4 protonation to 47.2% (⟨*Z*⟩ = +2.83) and drives a +0.60 e proton-uptake surge upon acidification to pH 6.5. Paired six-nitrogen conformer controls reveal that an unrestricted N···N < 3.35 Å contact rule labels 98.8% of +3 PEHA structures as compact because of covalent C_2_ neighbor proximity, whereas requiring at least one intervening nitrogen (k ≥ 2) reduces pooled contacts to 15.9% (spanning 0.0% to 42.7% across protonation placements). In explicit saline water, natural polyamines preserve extended terminal spans (14.54 ± 0.29 Å for spermine; 10.30 ± 0.30 Å for spermidine), dense first-shell hydration (3.05–3.77 H_2_O/N), high surface electrostatic potential (0.445 and 0.396 a.u.), and 0.0% short N···N contacts, whereas triprotonated PEHA shows reduced hydration (2.23–2.27 H_2_O/N) and transient non-local contacts (0.5%–4.3% across independent 2 ns restarts). Across published immune datasets, higher polyamine cationic charge and surface potential align with stronger monocyte NF-κB restraint, selective post-transcriptional IL-6 and IL-1β suppression (IC_50_ ≈ 2 μM), and in vivo downregulation of an 11-gene JAK–STAT/interferon module in mouse blood (Day 4 Δ = -1.312, exact P = 0.00649, q = 0.0195) and high-spermine human lupus mononuclear cells (Δ = -1.351, P = 0.100) without *JAK1* or *PTPN2* transcript depletion. Finally, cross-tissue human single-cell profiling highlights segregation between *IL1R2*-shielded myeloid *IL1B* sources and unshielded *IL1R1*^+^/*IL6ST*^+^ stromal amplifiers, defining both the dual-checkpoint rationale and the salt-screening and amine-oxidase boundaries that constrain unprotected exogenous polyamines.

## 1. Introduction

Aliphatic polyamines, notably putrescine, spermidine, and spermine, are ubiquitous low-molecular-weight polycations maintained at millimolar intracellular concentrations in mammalian tissues and released into the extracellular milieu during tissue injury, infection, and metabolic turnover (Pegg, 2016). Beyond their structural roles in nucleic acid stabilization and eukaryotic initiation factor 5A (eIF5A) hypusination (Puleston et al., 2019), biogenic polyamines act as endogenous metabolic checkpoints that restrain innate and adaptive inflammatory cascades. In lipopolysaccharide (LPS)-stimulated human peripheral blood mononuclear cells (PBMCs), exogenous spermine suppresses post-transcriptional synthesis of interleukin-6 (IL-6) and interleukin-1β (IL-1β) with half-maximal inhibitory concentrations (IC_50_) near 2 μM, while exerting weaker potency against tumor necrosis factor-α (TNF-α) and sparing constitutive transforming growth factor-β (TGF-β) release (Zhang et al., 1997; Zhang et al., 1999). More recently, intracellular spermine was shown to bind directly to the FERM and SH2 domains of Janus kinase 1 (JAK1), impairing cytokine-receptor engagement and attenuating downstream STAT phosphorylation triggered by type I/II interferons (IFNs), IL-2, and IL-6 in systemic autoimmunity and murine skin inflammation (Xu et al., 2024). Complementarily, spermidine enhances T-cell protein tyrosine phosphatase (TCPTP, encoded by *PTPN2*) activity in human monocytic THP-1 cells, suppressing IFN-γ-driven IL-6 and monocyte chemoattractant protein-1 (MCP-1) secretion (Morón et al., 2013).

A central unresolved question at the interface of biophysics and immunology is why mammalian anti-inflammatory regulation relies specifically on linear trimethylene (C_3_) and tetramethylene (C_4_) amine spacing—namely spermidine (C_3_–C_4_) and spermine (C_3_–C_4_–C_3_)—rather than denser synthetic ethylene-spaced (C_2_) polyamines such as pentaethylenehexamine (PEHA), longer polymethylene diamines such as 1,7-diaminoheptane, or biogenic heterocyclic monoamines such as histamine and tryptamine. Naively, if anti-inflammatory potency scaled solely with total basic nitrogen count, a six-nitrogen chain such as PEHA should outperform four-nitrogen spermine and three-nitrogen spermidine. Experimental observations consistently contradict this expectation: shorter diamines (putrescine and cadaverine) exhibit weak or high-threshold NF-κB and cytokine suppression compared with spermine and spermidine (Wawrzyniak et al., 2021; Xu et al., 2024), while synthetic ethylene-spaced polyamines frequently display poor biocompatibility and pH-dependent membrane perturbation (Bencini et al., 1999).

Evaluating structural explanations for these differences requires overcoming two common methodological pitfalls in computational polyamine modeling. First, assigning a single formal charge or protonation pattern ignores macroscopic p*K*_a_ depression and positional microstate heterogeneity when amine groups are separated by short spacers (Takeda et al., 1983; Kimberly & Goldstein, 1981). Second, classifying linear polyamines as “folded” or “collapsed” based on an unrestricted minimum nitrogen-nitrogen (N···N) distance conflates covalent nearest-neighbor geometry along C_2_ spacers with genuine long-range chain compaction, while single picosecond-scale trajectories can misrepresent transient contacts as equilibrium populations. At the cellular level, relating free-amine physical chemistry to tissue inflammation also requires accounting for physiological salt screening (150 mM Na^+^) (Manning, 1978; Kabir & Suresh Kumar, 2013), copper-dependent serum amine oxidase deamination and aldehyde cytotoxicity (Sharmin et al., 2001; Holbert et al., 2020), and the division of labor between myeloid cytokine producers and stromal cytokine amplifiers (Cordier-Dirikoc et al., 2022; Karlsson et al., 2021).

In this study, we establish a multi-scale framework linking polyamine spacer architecture to immune regulation using purely public molecular structures and peer-reviewed experimental datasets. First, we quantify macroscopic protonation equilibria across pH 3.0–11.5 and dissect local versus non-local N···N contact rules across 10,173 minimized conformers spanning matched C_2_, C_3_, and C_4_ six-nitrogen series and all symmetry-distinct PEHA protonation placements. Second, we compute quantum chemical van der Waals surface electrostatic potentials via density functional theory (DFT) in gas and aqueous continuum phases alongside 16.5 ns of all-atom explicit-water molecular dynamics (including multi-nanosecond independent restarts). Third, we benchmark these molecular descriptors against published head-to-head monocyte signaling assays, reanalyze human and mouse in vivo JAK–STAT transcriptomic cohorts by exact permutation testing, and map consensus receptor-decoy expression across 81 human single-cell populations to clarify both the mechanistic scope and the extracellular delivery boundaries of natural polyamines.

## 2. Materials and Methods

### 2.1 Chemical Panel and Macroscopic Protonation Thermodynamics

Eight representative amines were analyzed: four endogenous aliphatic biogenic polyamines—spermine (3-4-3 spacer motif, 4 basic nitrogens, C_10_), spermidine (3-4, 3 basic nitrogens, C_7_), putrescine (C_4_, 2 basic nitrogens), and cadaverine (C_5_, 2 basic nitrogens)—and four structural comparators: 1,7-diaminoheptane (C_7_ extended aliphatic diamine, 2 basic nitrogens), pentaethylenehexamine (PEHA, 2-2-2-2-2 ethylene-spaced hexamine, 6 basic nitrogens, C_10_), histamine (imidazole-ethyl, 2 basic nitrogens, C_5_), and tryptamine (indole-ethyl, 1 basic aliphatic nitrogen, C_10_). Macroscopic aqueous stepwise protonation constants (p*K*_a,1_…p*K*_a,m_ at 25°C, I ≈ 0.1 M) were compiled from potentiometric and ^13^C/^15^N NMR titrations (Palmer & Powell, 1974; Kimberly & Goldstein, 1981; Takeda et al., 1983; Bencini et al., 1999): spermine (10.86, 10.05, 8.82, 7.95), spermidine (10.89, 9.81, 8.35), putrescine (10.80, 9.63), cadaverine (10.93, 10.05), 1,7-diaminoheptane (10.98, 10.32), PEHA (9.92, 9.08, 7.87, 6.42, 4.75, 3.22), histamine (9.75, 6.04), and tryptamine (10.20).

For a molecule with m protonatable sites, macroscopic charge weights W_q_(pH) and fractional populations P_q_(pH) for net charge states q ∈ {0, 1, …, m} were evaluated across pH 3.0–11.5 (ΔpH = 0.05):

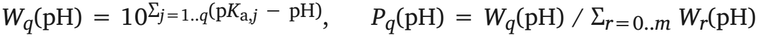

with W_0_(pH) ≡ 1. Mean net valence ⟨*Z*⟩(pH) = Σ_q=0_^m^ q P_q_(pH), fraction of protonated basic sites *f*_prot_(pH) = ⟨*Z*⟩ / m, acidification charge shift Δ⟨*Z*⟩ = ⟨*Z*⟩_6.5_ - ⟨*Z*⟩_7.4_, and hydrophobic carbon-to-charge ratio C/⟨*Z*⟩_7.4_ were tabulated for each compound. Initial 256-conformer single-microstate ensembles (RDKit ETKDGv3, seed 624; Wang et al., 2020) provided baseline terminal nitrogen percentiles.

### 2.2 Paired Six-Nitrogen Conformer Series and Non-Local Contact Definitions

To isolate backbone spacer geometry and proton placement from total nitrogen count, we constructed a paired computational design comprising 53 fixed-protonation structural inputs across three unbranched six-nitrogen chains—PEHA (C_2_ spacers) and matched homologues replacing every spacer with three (C_3_) or four (C_4_) methylenes—alongside fully protonated spermine (+4), spermidine (+3), putrescine (+2), cadaverine (+2), and 1,7-diaminoheptane (+2). Each nitrogen site along the six-nitrogen backbone was encoded in binary (1 = protonated, 0 = neutral), retaining one representative of each palindrome reversal pair (for example, `000111` represents protonation at sites 4, 5, and 6). This yielded 10 symmetry-distinct placements at +3 for each six-nitrogen chain (C_2_, C_3_, C_4_), plus 9 placements each at +2 and +4 for PEHA.

For every structural input, explicit hydrogens were added and 64 conformers were generated under each of three independent random seeds (17, 91, and 624; 192 conformers per input, 10,176 requested overall) using RDKit ETKDGv3 followed by MMFF94 energy minimization for up to 1,000 iterations without solvent or counterions. Exactly 10,173 of 10,176 structures achieved strict minimizer convergence (return code 0; three non-converged structures occurred in C_4_ and were excluded). Indexing backbone nitrogens sequentially from 1 to *N*_basic_, we evaluated minimum Euclidean N_*i*_···N_*j*_ distances under three nested index-separation rules at cutoffs of 3.00, 3.35, and 3.60 Å: (i) unrestricted pairs (j - i ≥ 1, k = 1, which includes covalent spacer neighbors), (ii) non-local pairs separated by at least one intervening nitrogen (j - i ≥ 2, k = 2), and (iii) long-range pairs separated by at least two intervening nitrogens (j - i ≥ 3, k = 3). Equal weights were assigned across converged conformers to characterize geometric descriptor sensitivity without assuming unknown solution microstate weights.

### 2.3 Density-Fitted DFT Surface Electrostatic Potential Calculations

Quantum chemical calculations were performed with PySCF (Sun et al., 2020) across nine fixed-charge molecular models representing the eight compounds (including two contrasting +3 PEHA placements: `101001` [`PEHA_A`] and `000111` [`PEHA_B`], and single imidazole tautomer protonation for histamine). For each model, 32 ETKDGv3 conformers (seed 624) were minimized with MMFF94 (up to 1,000 iterations), and the lowest-energy converged structure was selected. To test endpoint conformational sensitivity, both the shortest-span and longest-span converged MMFF94 minima among the 32 candidates were additionally evaluated for putrescine, cadaverine, spermidine, and spermine.

At fixed atomic coordinates, restricted Kohn–Sham (RKS) single-point calculations were executed with the PBE functional, def2-SVP basis set, density fitting, integration grid level 0, and self-consistent field (SCF) convergence threshold 10^-6^ *E*_h_ in both the gas phase and a domain-decomposition COSMO (ddCOSMO) aqueous dielectric continuum (*ε* = 78.36, *l*_max_ = 4, Lebedev order 11). All SCF calculations converged and satisfied Mulliken total-charge conservation. Molecular electrostatic potential V_S_ (in atomic units, *E*_h_/*e*) from nuclear charges and the polarized electron density was evaluated on exposed van der Waals spheres (600 Fibonacci directions per atom; atomic radii 1.55 Å for N, 1.70 Å for C, and 1.20 Å for H after removing interior overlapping points) and summarized via area-weighted surface mean, standard deviation, and 5th–95th percentiles.

### 2.4 All-Atom Explicit-Water Molecular Dynamics and Multi-Nanosecond Restarts

Explicit-water simulations were conducted using OpenMM 8.6.1 on CUDA hardware (Eastman et al., 2024) for seven aliphatic amine models: fully protonated spermine (+4), spermidine (+3), putrescine (+2), cadaverine (+2), 1,7-diaminoheptane (+2), and triprotonated PEHA models `101001` (`PEHA_A`) and `000111` (`PEHA_B`). Solute bonded and Lennard-Jones parameters were assigned from OpenFF 2.2.1 with MMFF94 partial charges in a 3.6 nm cubic periodic box solvated with rigid TIP3P water (∼ 1,470–1,489 water molecules), four NaCl ion pairs, and neutralizing Cl^-^ counterions. Long-range electrostatics were treated via particle-mesh Ewald (PME, 0.9 nm real-space cutoff), and dynamics were integrated at 300 K under constant-volume Langevin dynamics (Δ*t* = 2 fs).

In the primary batch, three independent seeds (624, 625, and 626) varying initial coordinates and velocities were energy-minimized, equilibrated for 100 ps, and sampled every 1 ps over 500 ps (21 × 0.5 ns = 10.5 ns production). Because one 500 ps trajectory of `PEHA_B` exhibited persistent non-local N···N proximity, we performed an independent repeatability test by re-initializing `PEHA_B` across three runs of 2,000 ps each (3 × 2.0 ns = 6.0 ns production; 16.5 ns total explicit-water sampling). Across all saved frames, we recorded terminal N_1_–N_*k*_ span, first-shell water coordination (water oxygens within 3.20 Å per nitrogen), Cl^-^ contact frequency (within 4.20 Å), and short N···N contacts under k ≥ 1, k ≥ 2, and k ≥ 3 rules.

### 2.5 Published Cytokine Benchmarks, Polyelectrolyte Salt Screening, and Exact Permutation Transcriptomics

Published head-to-head monocyte innate immune responses were compiled without cross-study pooling from Wawrzyniak et al. (2021) (LPS-stimulated human THP-1 NF-κB/AP-1 reporter activity at 0, 100, 1000, 10000 μM across all four biogenic polyamines, PMID 34289267) and Zhang et al. (1997) (LPS-stimulated human PBMC post-transcriptional IL-6, IL-1β, TNF, and TGF-β profiles across 0.03–3000 μM spermine with and without 10% fetal bovine serum or 2 mM aminoguanidine, PMID 9151701). Polyanion counterion-condensation thermodynamics and monovalent Na^+^ salt-dependence slopes (∂log_10_ K_d_ / ∂log_10_[Na^+^]) were taken from isothermal titration calorimetry (ITC) benchmarks at 293.15 K (Kabir & Suresh Kumar, 2013) and extrapolated to physiological [Na^+^] = 150 mM under Record–Manning polyelectrolyte theory (Manning, 1978; Record et al., 1978). Serum amine oxidase cytotoxicity thresholds (>50–85 μM free polyamine in 10% serum) were anchored to bovine serum amine oxidase assays (Sharmin et al., 2001; Holbert et al., 2020).

To evaluate intracellular JAK–STAT regulation in vivo and in human patient cells, we reanalyzed normalized expression matrices from Xu et al. (2024) (PMID 38908373): human systemic lupus erythematosus (SLE) PBMCs stratified by high versus low endogenous spermine (GEO `GSE218731`, n = 3 per group, transcripts per million [TPM]) and wild-type mouse whole blood treated with spermine versus PBS vehicle at Day 4 and Day 6 (`GSE222887`, n = 6 per group per time point, FPKM). A per-sample JAK–STAT/interferon-stimulated gene (ISG) score was defined as the mean log_2_(expression + 1) across 11 shared human–mouse gene symbols (*IFIT1, IFIT2, IFIT3, ISG15, MX1, MX2, OAS2, OAS3, RSAD2, STAT1*, and *IRF7*; *OAS1* lacked a direct one-to-one symbol match and was excluded). Exact two-sided permutation P-values were computed by enumerating all equal-size group partitions (C(6,3) = 20 for human PBMCs; C(12,6) = 924 for each mouse time point), followed by Benjamini–Hochberg (BH) false discovery rate (q) adjustment across the three primary contrasts and across all 39 single-gene tests (11 ISGs plus *JAK1* and *PTPN2*). Sensitivity checks varied the pseudocount (0.1 versus 1.0), performed leave-one-sample-out deletion, and excluded murine *Mx2* (annotated as a polymorphic pseudogene).

Consensus human single-cell transcriptomic profiles (normalized transcripts per million, nTPM) across 81 cell types were obtained from the Human Protein Atlas version 23 (`rna_single_cell_type.tsv`, CC BY 4.0; Karlsson et al., 2021). For each cell category, we evaluated the IL-1 agonist-to-decoy receptor transcript ratio (IL1R1 + 0.5)/(IL1R2 + 0.5) and the JAK1-coupled gp130-to-alpha-receptor ratio (IL6ST + 0.5)/(IL6R + 0.5), treating cross-tissue consensus categories strictly as anatomical baseline profiles rather than paired lesional biopsies.

## 3. Results

### 3.1 Trimethylene and Tetramethylene Spacers Maintain Full Physiological Protonation, Whereas Ethylene Spacing Triggers p*K*_a_ Depression and Acid-Induced Charge Surge

Macroscopic protonation equilibria across pH 3.0–11.5 separate the four natural C_3_/C_4_/C_5_ biogenic polyamines sharply from the synthetic C_2_-spaced hexamine PEHA and heterocyclic monoamines (**Figure 1A, Table 1**). Because at least three methylene carbons separate adjacent amine groups in putrescine, cadaverine, spermidine, and spermine, electrostatic repulsion between neighboring ammonium centers remains moderate, keeping their lowest macroscopic p*K*_a_ ≥ 7.95. Consequently, at physiological pH 7.4, 94.1% of basic nitrogen sites in spermine (⟨*Z*⟩ = +3.77, fully protonated +4 state probability *P*_*q*=+4_ = 77.4%), 96.6% in spermidine (⟨*Z*⟩ = +2.90, *P*_*q*=+3_ = 89.9%), 99.7% in putrescine (⟨*Z*⟩ = +1.99), and 99.9% in cadaverine (⟨*Z*⟩ = +2.00) carry positive charge. Lowering pH to 6.5, typical of inflamed interstitial microenvironments, alters mean valence by at most +0.20 e in spermine and +0.09 e in spermidine.

**Table 1.**
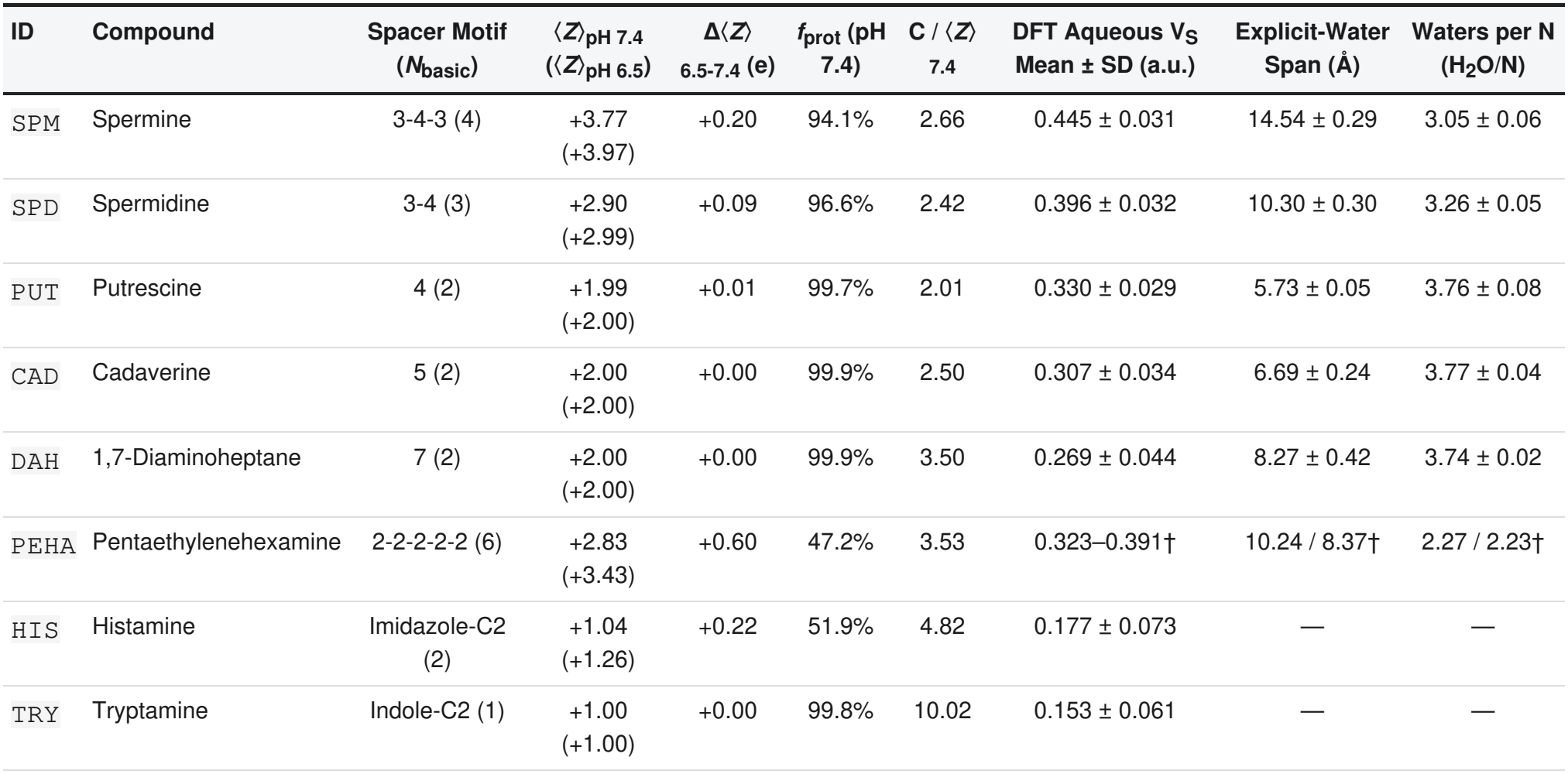
Summary of physiological protonation equilibria, ddCOSMO aqueous DFT surface electrostatic potential (V_S_), and explicit-water PME molecular dynamics (3 × 500 ps seed mean ± SD). †Triprotonated PEHA evaluated at contrasting charge placements `101001` (`PEHA_A`, first entry) and `000111` (`PEHA_B`, second entry).

| **ID** | **Compound** | **Spacer Motif (*N*<sub>basic</sub>)** | **⟨*Z*⟩<sub>pH 7.4</sub> (⟨*Z*⟩<sub>pH 6.5</sub>)** | **Δ⟨*Z*⟩<sub>6.5-7.4</sub> (e)** | ***f*<sub>prot</sub> (pH 7.4)** | **C / ⟨*Z*⟩<sub>7.4</sub>** | **DFT Aqueous V<sub>S</sub> Mean ± SD (a.u.)** | **Explicit-Water Span (Å)** | **Waters per N (H<sub>2</sub>O/N)** |
|---|---|---|---|---|---|---|---|---|---|
| SPM | Spermine | 3-4-3 (4) | +3.77 (+3.97) | +0.20 | 94.1% | 2.66 | 0.445 ± 0.031 | 14.54 ± 0.29 | 3.05 ± 0.06 |
| SPD | Spermidine | 3-4 (3) | +2.90 (+2.99) | +0.09 | 96.6% | 2.42 | 0.396 ± 0.032 | 10.30 ± 0.30 | 3.26 ± 0.05 |
| PUT | Putrescine | 4 (2) | +1.99 (+2.00) | +0.01 | 99.7% | 2.01 | 0.330 ± 0.029 | 5.73 ± 0.05 | 3.76 ± 0.08 |
| CAD | Cadaverine | 5 (2) | +2.00 (+2.00) | +0.00 | 99.9% | 2.50 | 0.307 ± 0.034 | 6.69 ± 0.24 | 3.77 ± 0.04 |
| DAH | 1,7-Diaminoheptane | 7 (2) | +2.00 (+2.00) | +0.00 | 99.9% | 3.50 | 0.269 ± 0.044 | 8.27 ± 0.42 | 3.74 ± 0.02 |
| PEHA | Pentaethylenehexamine | 2-2-2-2-2 (6) | +2.83 (+3.43) | +0.60 | 47.2% | 3.53 | 0.323–0.391† | 10.24 / 8.37† | 2.27 / 2.23† |
| HIS | Histamine | Imidazole-C2 (2) | +1.04 (+1.26) | +0.22 | 51.9% | 4.82 | 0.177 ± 0.073 | — | — |
| TRY | Tryptamine | Indole-C2 (1) | +1.00 (+1.00) | +0.00 | 99.8% | 10.02 | 0.153 ± 0.061 | — | — |

**Figure 1.**
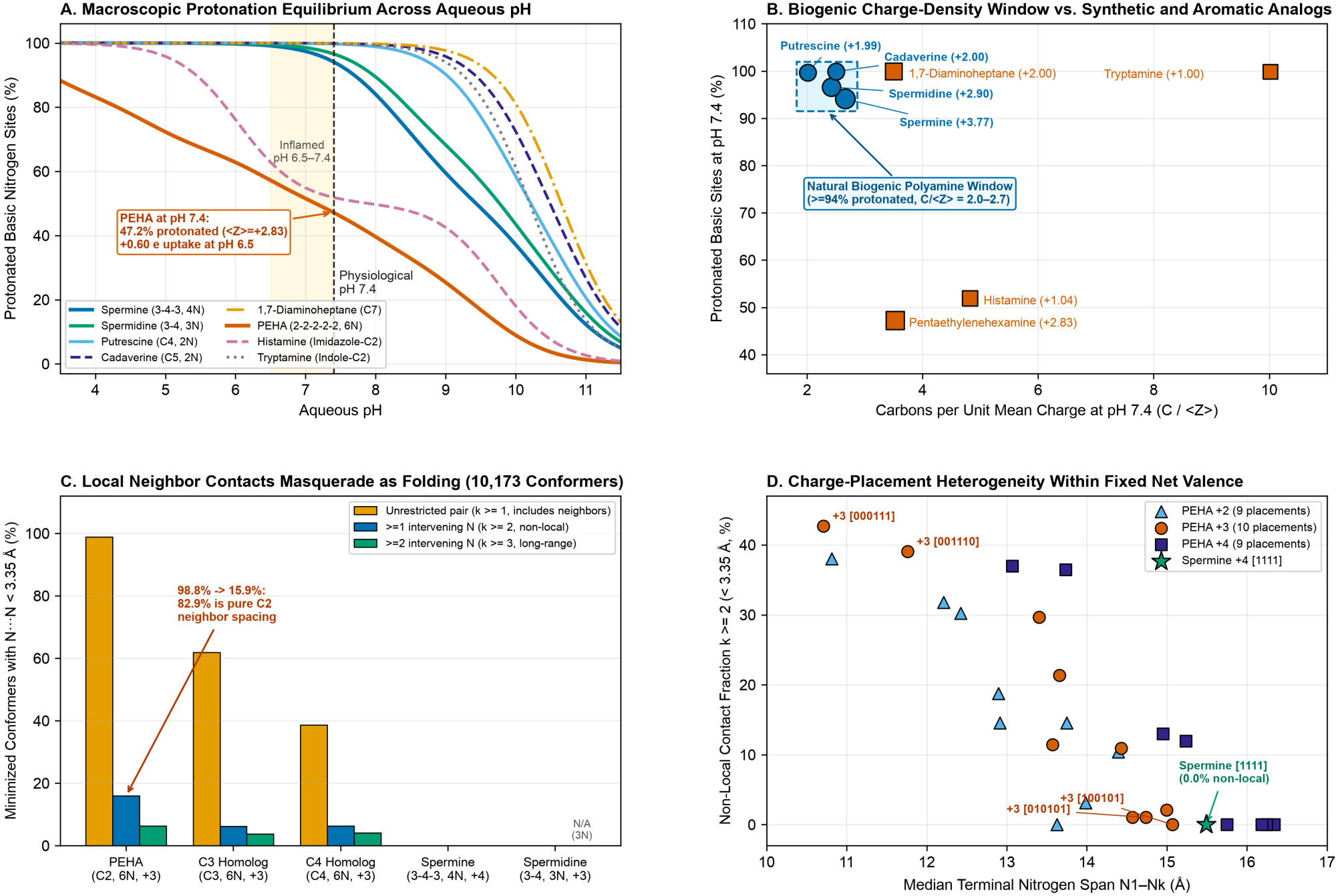

In PEHA, five consecutive C_2_ spacers compress six basic nitrogens into a 10-carbon backbone, driving stepwise p*K*_a_ values down to 6.42, 4.75, and 3.22. At pH 7.4, only 47.2% of PEHA nitrogen sites are protonated (⟨*Z*⟩ = +2.83, lower than four-nitrogen spermine; *P*_*q*=+6_ = 0.0%). Acidification from pH 7.4 to pH 6.5 causes PEHA to absorb +0.60 e of additional charge (⟨*Z*⟩ = +3.43), characteristic of proton-sponge buffering linked to endosomal and plasma-membrane destabilization. Plotting physiological protonation efficiency (*f*_prot_) against carbon-to-charge ratio (C/⟨*Z*⟩_7.4_) isolates all four endogenous biogenic polyamines within a compact hydrophilic polycation regime (*f*_prot_ ≥ 94.1%, C/⟨*Z*⟩_7.4_ = 2.01–2.66), whereas 1,7-diaminoheptane (C/⟨*Z*⟩ = 3.50), PEHA (*f*_prot_ = 47.2%, C/ ⟨*Z*⟩ = 3.53), histamine (⟨*Z*⟩ = +1.04), and tryptamine (C/⟨*Z*⟩ = 10.02) fall outside this window (**Figure 1B**).

### 3.2 Paired Six-Nitrogen Ensembles Demonstrate That Local C_2_ Contacts Masquerade as Chain Folding and Conceal Charge-Placement Heterogeneity

Because half-protonated PEHA at pH 7.4 carries simultaneous ammonium donors and unprotonated amine acceptors, short N···N distances are frequently interpreted as evidence of global chain folding. Across our 10,173 converged MMFF94 conformers, an unrestricted N···N < 3.35 Å rule (k ≥ 1) labeled 98.8% (1,897 / 1,920) of +3 PEHA structures as positive (**Figure 1C**). However, five of the 15 nitrogen pairs in a six-nitrogen chain are immediate covalent neighbors along two-carbon spacers. Requiring at least one intervening nitrogen (k ≥ 2) reduced the +3 PEHA contact rate from 98.8% to 15.9% (306 / 1,920); requiring two intervening nitrogens (k ≥ 3) reduced it further to 6.4% (122 / 1,920). Thus, 82.9 percentage points (1,591 of 1,897 hits) under the unrestricted rule arose purely from local C_2_ spacer geometry rather than chain collapse. This separation persisted across cutoffs of 3.00 Å (96.2% versus 14.9%) and 3.60 Å (99.0% versus 16.1%).

Controlling total nitrogen count and charge assignments across matched +3 six-nitrogen homologues confirmed this descriptor bias (**Figure 1C**): while unrestricted k ≥ 1 hit rates dropped steeply from C_2_ PEHA (98.8%) to the C_3_ (61.9%) and C_4_ (38.6%) homologues, non-local k ≥ 2 rates for C_3_ (6.2%) and C_4_ (6.3%) were nearly identical. Fully protonated natural polyamines (`SPM` +4, `SPD` +3, `PUT` +2, `CAD` +2) and `DAH` (+2) registered 0.0% short contacts under every rule.

Furthermore, a single formal valence conceals pronounced geometric heterogeneity across protonation microstates (**Figure 1D**). Among the 10 symmetry-distinct +3 placements of PEHA, unrestricted k ≥ 1 rates exceeded 97.3% for every placement, yet non-local k ≥ 2 fractions spanned from 0.0% (`100101`, 0 / 192 conformers, median terminal span 15.07 Å) to 42.7% (`000111`, 82 / 192 conformers, median span 10.71 Å). Across pooled PEHA valences (+2, +3, +4), median terminal spans expanded from 13.29 to 14.20 to 15.71 Å while pooled k ≥ 2 fractions declined from 17.9% to 15.9% to 10.9%. Positional variation within +3 PEHA (42.7 percentage points) therefore exceeds the pooled difference between +2 and +4 charge states.

### 3.3 Quantum Chemical Surface Electrostatics and 16.5 ns Explicit-Water Dynamics Distinguish Biogenic Hydration Registers from Transient Analog Compaction

To examine how charge distribution translates into electrostatic recognition and aqueous solvation, we combined density-fitted PBE/def2-SVP calculations with 16.5 ns of explicit-water PME molecular dynamics (**Figure 2**). In the ddCOSMO aqueous dielectric (*ε* = 78.36), area-weighted mean van der Waals surface electrostatic potential (V_S_) decreased monotonically across the endogenous polyamine hierarchy: spermine (0.445 ± 0.031 a.u., 5th–95th percentile [0.404, 0.503]) > spermidine (0.396 ± 0.032 a.u.) > putrescine (0.330 ± 0.029 a.u.) > cadaverine (0.307 ± 0.034 a.u.) (**Figure 2A, Table 1**). Extending the diamine carbon chain at constant +2 charge diluted surface electrostatic potential further in 1,7-diaminoheptane (0.269 ± 0.044 a.u.), consistent with spreading +2 e over a larger hydrophobic surface. Comparing the shortest-span and longest-span MMFF94 conformers for each natural polyamine shifted V_S_ only modestly (0.445–0.452 a.u. for spermine; 0.396–0.412 a.u. for spermidine; 0.330– 0.340 a.u. for putrescine; 0.306–0.319 a.u. for cadaverine), preserving rank order across conformational endpoints. By contrast, +3 PEHA varied substantially between extended placement `101001` (V_S_ = 0.323 a.u., span 15.34 Å) and compact placement `000111` (V_S_ = 0.391 a.u., span 2.69 Å), while monovalent histamine (0.177 a.u.) and tryptamine (0.153 a.u.) exhibited less than half the surface positive potential of spermine.

**Figure 2.**
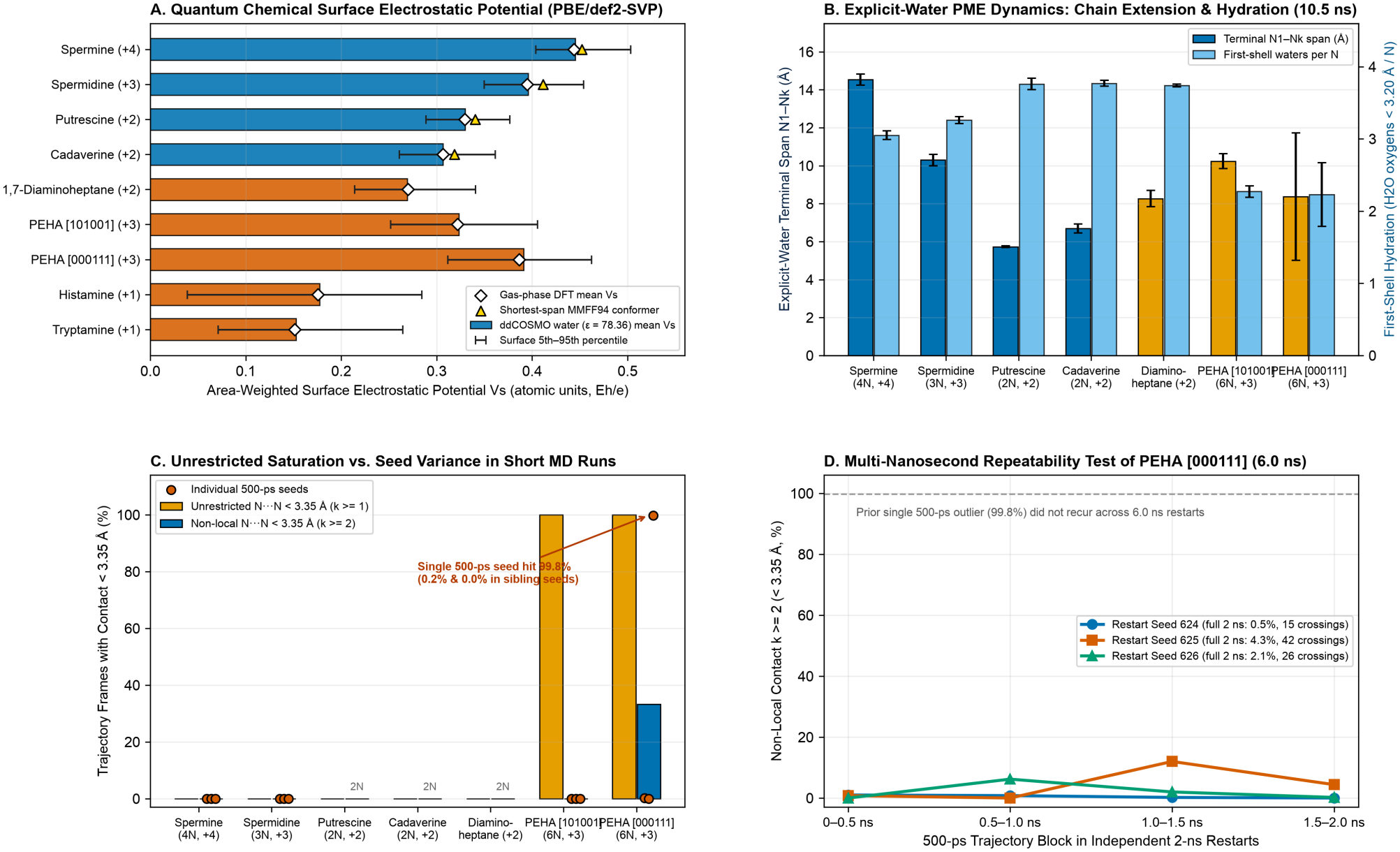

In explicit TIP3P saline water (3 × 500 ps per model = 10.5 ns primary production), all four natural polyamines maintained extended, well-hydrated conformations across independent seeds: mean terminal N_1_–N_*k*_ spans were 14.54 ± 0.29 Å for spermine, 10.30 ± 0.30 Å for spermidine, 5.73 ± 0.05 Å for putrescine, and 6.69 ± 0.24 Å for cadaverine, with 3.05 to 3.77 first-shell water oxygens coordinated per nitrogen (**Figure 2B**) and 0.0% short N···N contacts (< 3.35 Å) under both unrestricted and non-local rules (**Figure 2C**). Triprotonated PEHA models `101001` and `000111` coordinated ∼28%–39% fewer first-shell waters per nitrogen (2.27 ± 0.08 and 2.23 ± 0.44 H_2_O/N) and saturated the unrestricted k ≥ 1 metric at 100.0% across all 3,000 frames. Under the non-local k ≥ 2 metric, `PEHA_A` (`101001`) gave 0.0% contacts in all three seeds, whereas `PEHA_B` (`000111`) yielded 0.2%, 0.0%, and 99.8% across its three 500 ps runs (**Figure 2C**).

To test whether that 99.8% trajectory represented an equilibrium folded state or finite-sampling trapping, we executed three independent 2,000 ps restarts (6.0 ns total) of `PEHA_B` (**Figure 2D**). Non-local k ≥ 2 contact fractions over the three 2 ns runs were 0.5% (mean span 10.45 Å, 15 threshold crossings), 4.3% (mean span 7.85 Å, 42 crossings), and 2.1% (mean span 8.80 Å, 26 crossings); the 99.8% lock did not recur. Thus, in explicit water, natural C_3_/C_4_ polyamines act as extended, uniformly hydrated linear polycations, whereas partial protonation along C_2_-spaced PEHA reduces per-nitrogen hydration and permits intermittent, kinetically variable non-local contacts rather than obligate static collapse.

### 3.4 Polyamine Charge Hierarchy Mirrors Monocyte Signaling Restraint and In Vivo JAK1–STAT Transcriptomic Suppression Within Salt and Oxidase Boundaries

Comparing these molecular properties against published head-to-head human monocyte data clarifies both the utility and limits of monomer electrostatics (**Figure 3A**). In LPS-stimulated human THP-1 monocytes tested simultaneously across all four natural polyamines (Wawrzyniak et al., 2021), spermine (+4, V_S_ = 0.445 a.u.) and spermidine (+3, V_S_ = 0.396 a.u.) reduced residual NF-κB/AP-1 reporter activation to 45%, 27%, and 21% and to 51%, 53%, and 35% of stimulated control at 100, 1,000, and 10,000 μM, respectively, and both significantly suppressed human PBMC IL-6 secretion at 100 μM. Divalent diamines showed weak potency: cadaverine (V_S_ = 0.307 a.u.) reduced reporter output only to 82%, 71%, and 62% (significant solely at 10,000 μM), while putrescine (V_S_ = 0.330 a.u.) remained near baseline (98%, 81%, and 92%). Across the four biogenic polyamines, suppression rank correlated with aqueous V_S_ (Spearman *ρ* = 0.80) and formal valence (*ρ* = 0.949), while the minor inversion between putrescine and cadaverine confirms that static monomer electrostatics alone cannot distinguish weak divalent homologues without accounting for cellular uptake and target binding.

**Figure 3.**
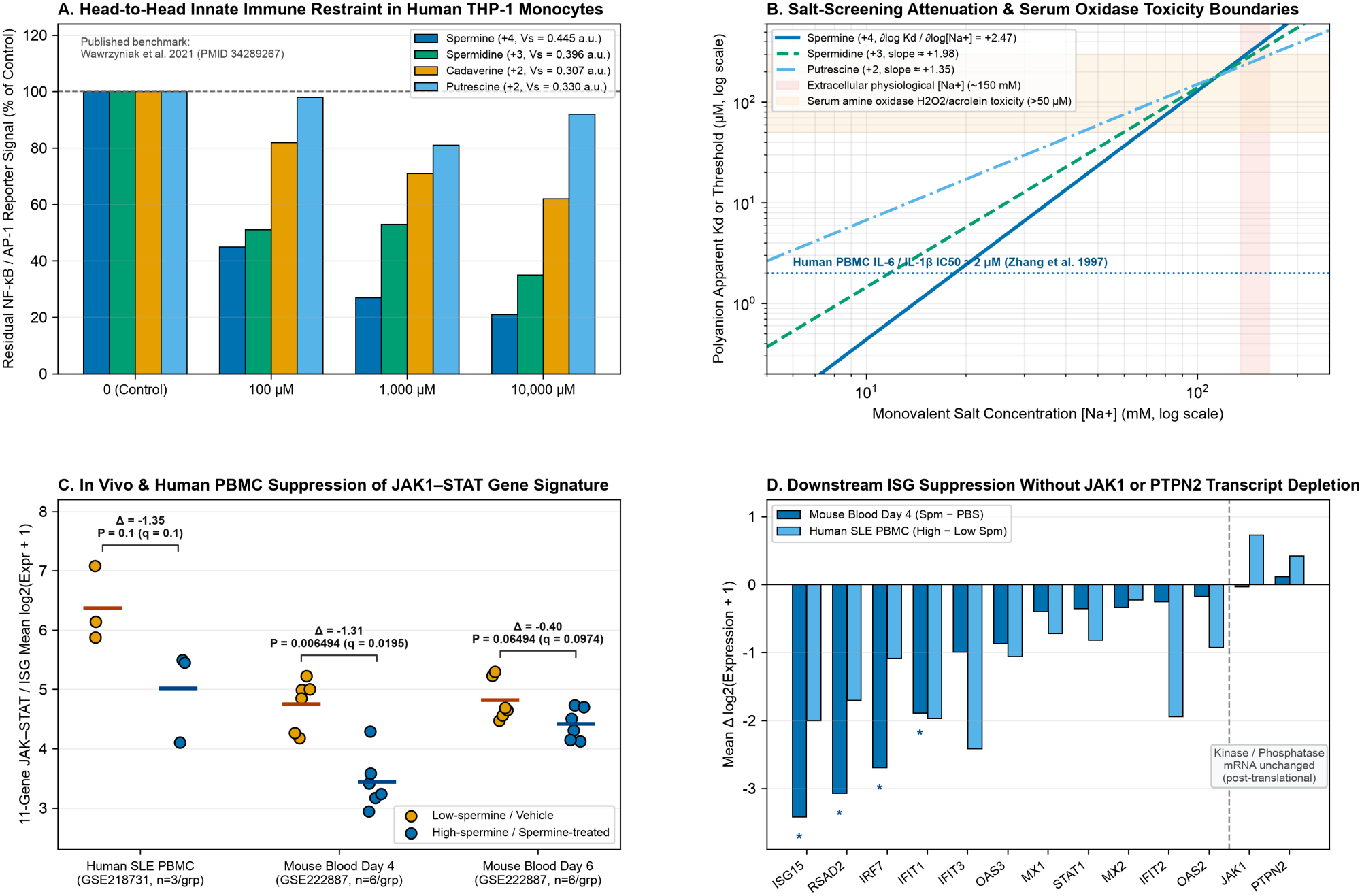

In primary human PBMCs, spermine exhibits pronounced post-transcriptional selectivity across inflammatory mediators (Zhang et al., 1997): synthesis of IL-6 (>90% maximal suppression) and IL-1β (∼ 65% maximal suppression) is inhibited at IC_50_ ≈ 2 μM, whereas TNF-α suppression requires higher concentrations (IC_50_ = 20 ± 15 μM in 10% serum versus 8 ± 4 μM serum-free and 8 ± 6 μM with 2 mM aminoguanidine) and constitutive TGF-β levels show no significant reduction. However, two extracellular physical-chemical barriers constrain unprotected free polyamines (**Figure 3B**). First, isothermal titration calorimetry on model polyanionic lattices shows that polyamine binding is overwhelmingly entropy-driven by counterion release (Δ*H*° > 0, -*T*Δ*S*° ≈ -7.0 to -8.4 kcal/mol; Kabir & Suresh Kumar, 2013), causing apparent dissociation constants (K_d_) for tetravalent spermine (∂log_10_ K_d_ / ∂log_10_[Na^+^] = +2.47 to +3.03) to weaken by 30- to 80-fold at physiological extracellular salinity ([Na^+^] = 150 mM). Second, in serum- or tissue-fluid-containing environments, copper-dependent amine oxidases deaminate unprotected free spermine and spermidine into hydrogen peroxide (H_2_O_2_), aminoaldehydes, and acrolein, triggering steep cytotoxicity above 50–85 μM (Sharmin et al., 2001; Holbert et al., 2020).

Downstream of cytokine secretion, natural polyamines also regulate intracellular receptor signaling via distinct protein targets: spermine binds directly to JAK1 FERM/SH2 domains (K_d_ = 73.1 μM for spermine versus 800 μM for spermidine and 1,000 μM for putrescine; Xu et al., 2024), whereas spermidine promotes PTPN2-dependent dephosphorylation in THP-1 monocytes (Morón et al., 2013) without detectable binding to isolated TCPTP catalytic domains in vitro (Ylilauri et al., 2013). Note that simple single-site occupancy C/(K_d_ + C) at 0.2–1.2 μM nominal extracellular concentration would engage <1.7% of JAK1 (`0.27%–1.62%` for spermine; `0.025%–0.15%` for spermidine), underscoring that intracellular JAK1 engagement relies on active polyamine transport and millimolar endogenous pools rather than passive extracellular equilibrium.

Our independent exact-permutation reanalysis of published human SLE PBMCs (`GSE218731`) and murine whole-blood transcriptomes (`GSE222887`) from Xu et al. (2024) confirmed coordinated in vivo suppression of the 11-gene JAK–STAT/ISG signature (**Figure 3C, Table 2**). In mouse blood on Day 4 following spermine administration, the mean log_2_(FPKM + 1) signature score decreased by -1.312 relative to vehicle (two-sided exact permutation P = 0.00649, three-contrast BH q = 0.0195). Every single one of the 11 signature genes decreased on Day 4 (**Figure 3D**), with four genes surviving 39-test BH correction individually (*ISG15, RSAD2*, and *IRF7*, each P = 0.00216, q = 0.0281; *IFIT1*, P = 0.00433, q = 0.0338). Leave-one-sample-out deletion preserved the Day 4 contrast between -1.48 and -1.21, and removing murine *Mx2* yielded Δ = -1.410 (P = 0.00649). On Day 6, the composite difference moderated to -0.397 (P = 0.0649, q = 0.0974). In human SLE PBMCs (n = 3 per group), high-spermine samples showed complete group separation below low-spermine samples (Δ = -1.351, exact P = 0.100, the theoretical minimum two-sided permutation P-value for 3 versus 3; q = 0.100). Crucially, *JAK1* (Δ = -0.031, P = 0.831 on Day 4) and *PTPN2* (Δ = +0.120, P = 0.489) mRNA levels remained unchanged across cohorts (**Figure 3D**), consistent with post-translational modulation of JAK1 kinase signaling rather than transcriptional downregulation of the kinase itself.

**Table 2.** Exact two-sided permutation reanalysis of the shared 11-gene JAK–STAT / interferon-stimulated signature (IFIT1, IFIT2, IFIT3, ISG15, MX1, MX2, OAS2, OAS3, RSAD2, STAT1, IRF7) and control JAK1 / PTPN2 transcripts in published human and mouse cohorts.

| **Cohort & GEO Accession** | **Comparison (n per group)** | **Expression Unit** | **11-Gene JAK–STAT Δlog<sub>2</sub>(Expr+1)** | **Δlog<sub>2</sub> (Pseudocount 0.1)** | **Exact Two-Sided Permutation P** | **Primary BH q** | ***JAK1* mRNA Δlog<sub>2</sub> (P)** | ***PTPN2* mRNA Δlog<sub>2</sub> (P)** |
|---|---|---|---|---|---|---|---|---|
| Human SLE PBMC (GSE218731) | High vs. Low Spermine (3 vs. 3) | TPM | -1.351 | -1.414 | 0.1000 | 0.1000 | +0.729 (0.20) | +0.427 (0.10) |
| Mouse Blood Day 4 (GSE222887) | Spermine vs. Vehicle (6 vs. 6) | FPKM | -1.312 | -1.392 | 0.00649 | 0.0195 | -0.031 (0.83) | +0.120 (0.49) |
| Mouse Blood Day 6 (GSE222887) | Spermine vs. Vehicle (6 vs. 6) | FPKM | -0.397 | -0.361 | 0.0649 | 0.0974 | -0.238 (0.069) | -0.028 (0.78) |

### 3.5 Cross-Tissue Human Single-Cell Atlas Reveals Segregation Between *IL1R2*-Shielded Myeloid *IL1B* Sources and Unshielded *IL1R1*^+^/*IL6ST*^+^ Stromal Amplifiers

To place dual polyamine restraint—post-transcriptional myeloid IL-1β/IL-6 suppression and downstream gp130–JAK1/PTPN2 modulation—into a tissue-level context relevant to cutaneous inflammation, we examined consensus single-cell transcriptomic profiles across all 81 human cell populations in the Human Protein Atlas v23, highlighting 15 skin-resident and infiltrating cell categories (**Figure 4A, Table 3**). Because HPA v23 aggregates single-cell RNA-seq across healthy human tissues rather than paired inflamed skin biopsies, these distributions define baseline anatomical receptor architecture rather than lesional receptor switching.

**Table 3.** Consensus baseline transcript abundance (nTPM) of innate TLR4 sensing, IL-1 agonist/decoy receptors, and JAK1-coupled gp130 (IL6ST) trans-signaling components across representative myeloid, epidermal, and stromal human cell categories (Human Protein Atlas v23).

| **Consensus Cell Category (HPA v23)** | **Anatomical Role** | ***TLR4* (nTPM)** | ***IL1B* (nTPM)** | ***IL1R1* (nTPM)** | ***IL1R2* Decoy (nTPM)** | **Agonist/ Decoy Ratio** | ***IL6* (nTPM)** | ***IL6ST* / gp130 (nTPM)** | **gp130 / *IL6R* Ratio** |
|---|---|---|---|---|---|---|---|---|---|
| Monocytes | Infiltrating myeloid | 178.0 | 11,738.5 | 8.7 | 144.4 | 0.06 | 160.7 | 51.0 | 0.9 |
| Macrophages | Tissue myeloid | 80.4 | 1,989.9 | 38.4 | 227.1 | 0.17 | 26.6 | 87.1 | 1.2 |
| Langerhans cells | Epidermal sentinel | 2.8 | 1,973.0 | 218.5 | 1,470.9 | 0.15 | 51.8 | 94.5 | 1.0 |
| Basal keratinocytes | Epidermal barrier | 0.7 | 21.8 | 13.8 | 114.3 | 0.12 | 13.1 | 74.8 | 2.7 |
| Fibroblasts | Stromal amplifier | 20.4 | 5.2 | 126.4 | 2.3 | 45.32 | 109.1 | 323.3 | 21.0 |
| Endothelial cells | Microvascular | 41.6 | 5.0 | 114.2 | 4.4 | 23.41 | 239.2 | 402.9 | 44.8 |
| Smooth muscle cells | Vascular mural | 15.0 | 5.6 | 62.0 | 3.0 | 17.86 | 310.9 | 204.1 | 9.4 |
| Adipocytes | Subcutaneous niche | 36.1 | 10.6 | 106.3 | 1.3 | 59.33 | 182.3 | 225.0 | 57.8 |

**Figure 4.**
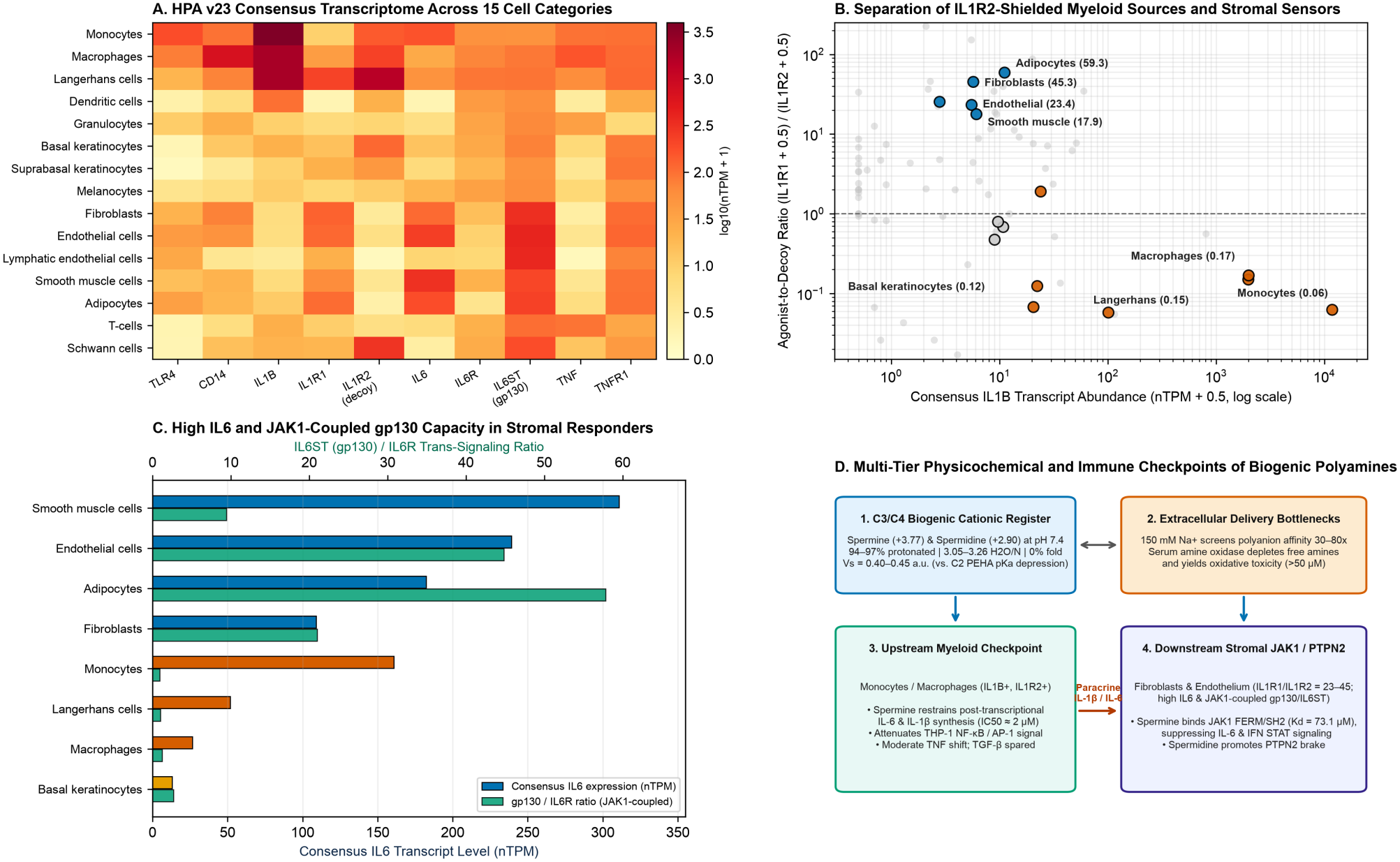

Across all 81 cell categories, innate bacterial LPS-sensing transcripts (*TLR4* and *CD14*) and *IL1B* mRNA localize predominantly to myeloid populations: monocytes (*TLR4* 178.0 nTPM, *IL1B* 11,738.5 nTPM), macrophages (*TLR4* 80.4 nTPM, *IL1B* 1,989.9 nTPM), and epidermal Langerhans cells (*IL1B* 1,973.0 nTPM), with lower baseline expression in basal keratinocytes (*IL1B* 21.8 nTPM). Notably, every high-*IL1B* population co-expresses abundant non-signaling decoy receptor *IL1R2* (144.4 nTPM in monocytes, 227.1 nTPM in macrophages, 1,470.9 nTPM in Langerhans cells, and 114.3 nTPM in basal keratinocytes), yielding low agonist-to-decoy transcript ratios (IL1R1+0.5)/(IL1R2+0.5) between 0.06 and 0.17 (**Figure 4B, Table 3**).

Conversely, structural stromal and vascular populations express minimal *IL1B* (5.0–10.6 nTPM) and negligible *IL1R2* decoy transcript (1.3–4.4 nTPM) alongside high signaling receptor *IL1R1* (62.0–126.4 nTPM), resulting in >100- to >250-fold higher baseline agonist-to-decoy transcript ratios in fibroblasts (45.32), microvascular endothelial cells (23.41), vascular smooth muscle cells (17.86), and adipocytes (59.33) (**Figure 4B**). Consistent with functional human skin studies demonstrating that dermal fibroblasts act as primary IL-1 sensors that amplify sterile skin inflammation (Cordier-Dirikoc et al., 2022), these stromal populations express abundant *IL6* (109.1– 310.9 nTPM) and high levels of the signal-transducing subunit *IL6ST*/gp130 (204.1–402.9 nTPM), exceeding classical membrane *IL6R* by 9.4- to 57.8-fold (**Figure 4C**). Because gp130 trans-signaling depends obligately on JAK1 activation (Rose-John et al., 2023), this two-compartment architecture explains how natural polyamines can intercept tissue inflammation at two complementary nodes (**Figure 4D**): restraining upstream myeloid IL-1β and IL-6 translation while dampening downstream gp130–JAK1/STAT signaling in stromal responders.

## 4. Discussion

### 4.1 Spacer Length as an Electrostatic Valve Balancing Cationic Register and Hydration

Our combined thermodynamic, conformational, DFT, and explicit-water molecular dynamics analyses explain why natural immunomodulatory polyamines conserve C_3_ and C_4_ methylene spacers. Separating basic nitrogens by three or four carbons keeps nearest-neighbor ammonium repulsion sufficiently low that all sites remain >94% protonated at pH 7.4, generating a high, uniform positive surface potential (V_S_ = 0.396–0.445 a.u.) and dense per-nitrogen hydration (3.05–3.26 H_2_O/N) along an extended chain (10.30–14.54 Å) devoid of intramolecular N···N self-contacts. Shortening spacers to two carbons (C_2_) in PEHA introduces severe neighbor repulsion that depresses half of its six nitrogens below physiological pH (⟨*Z*⟩ = +2.83, *f*_prot_ = 47.2%), reduces first-shell hydration to 2.23–2.27 H_2_O/N, and creates a steep +0.60 e proton-uptake step between pH 7.4 and inflamed pH 6.5. Conversely, lengthening spacers beyond C_4_/C_5_ in aliphatic diamines (such as 1,7-diaminoheptane, C/⟨*Z*⟩ = 3.50, V_S_ = 0.269 a.u.) dilutes surface electrostatic potential without increasing net valence.

Methodologically, our 10,173-conformer paired series and 16.5 ns explicit-water restarts resolve an important ambiguity in modeling flexible polyamines. An unrestricted minimum N···N distance cutoff (k ≥ 1) produces near-universal (98.8%–100%) “contact” labels in C_2_-spaced chains simply because covalent –NH–CH_2_–CH_2_–NH– neighbors reside within 3.35 Å even in extended conformations. Excluding immediate backbone neighbors (k ≥ 2) reveals strong sensitivity to proton placement (0.0% to 42.7% in MMFF94 ensembles) and transient, multi-transition contact behavior (0.5%–4.3% over 2 ns trajectories) in explicit water. Future simulations of partially protonated polyamines should therefore report pair-resolved non-local contacts (k ≥ 2), multi-seed restarts, and constant-pH or microstate-weighted ensembles rather than relying on single fixed-charge short runs.

### 4.2 Dual-Node Immune Restraint Versus Extracellular Bioavailability Constraints

Integrating published cellular assays with our transcriptomic reanalyses highlights that spermine and spermidine do not act through a single indiscriminate anti-inflammatory switch. At the ligand-production level, spermine selectively restrains post-transcriptional macrophage IL-6 and IL-1β synthesis at low micromolar concentrations while preserving baseline TGF-β and requiring higher thresholds to inhibit TNF-α (Zhang et al., 1997). At the receptor-signaling level, intracellular spermine directly engages JAK1 FERM/SH2 domains (K_d_ = 73.1 μM) to attenuate cytokine-driven STAT phosphorylation—reflected in the robust Day 4 in vivo suppression of the 11-gene JAK–STAT/ISG signature (P = 0.00649, q = 0.0195) without *JAK1* mRNA loss (Xu et al., 2024)—while spermidine activates PTPN2-dependent phosphatase restraint despite an ∼11-fold weaker direct affinity for JAK1 (K_d_ = 800 μM) (Morón et al., 2013). In tissues organized like human skin, where consensus single-cell profiles show *IL1R2*-shielded myeloid *IL1B* producers paired with unshielded *IL1R1*^+^/*IL6ST*^+^ stromal IL-6 amplifiers (Cordier-Dirikoc et al., 2022; Paul & Kang, 2013; Xu et al., 2024), simultaneous restraint of myeloid cytokine translation and stromal gp130–JAK1 signaling offers a coherent multi-tier mechanism for dampening chronic inflammatory amplification in barrier-disrupted dermatoses, including seborrheic dermatitis, severe scalp scaling, and flaky skin conditions.

At the same time, our physicochemical analysis makes clear why dosing unformulated free polyamine salts onto inflamed tissues faces severe kinetic bottlenecks. Physiological extracellular salinity (150 mM Na^+^) screens counterion-release binding to anionic cell-surface or extracellular targets by 30- to 80-fold (Kabir & Suresh Kumar, 2013), while soluble amine oxidases in serum or exudate rapidly oxidize unprotected free spermine and spermidine into cytotoxic H_2_O_2_ and acrolein above 50 μM (Sharmin et al., 2001; Holbert et al., 2020). Overcoming this narrow window in translational applications requires local non-oxidative microenvironment stabilization and controlled delivery rather than escalating bulk free-amine concentrations.

### 4.3 Limitations

Several boundaries frame the interpretation of our results. First, fixed-topology molecular dynamics (OpenFF 2.2.1 with MMFF94 partial charges) cannot sample dynamic proton hopping across PEHA nitrogen sites, and DFT surface potentials in ddCOSMO continuum solvent do not capture explicit hydrogen-bonding entropies or binding free energies. Second, monomer surface electrostatic potential and formal valence share high rank correlation across the four natural polyamines (*ρ* = 0.80 and 0.949 against THP-1 NF-κB suppression); larger held-out amine panels measured under identical serum-free or oxidase-inhibited conditions are required to determine whether 3D electrostatic descriptors outperform simple charge-and-size baselines. Third, our exact permutation reanalysis of `GSE218731` and `GSE222887` re-examines cohorts from the primary JAK1 discovery study (Xu et al., 2024) without controlling for whole-blood leukocyte shifts or direct intracellular free-spermine quantification, and the HPA v23 single-cell analysis reflects cross-tissue baseline mRNA categories rather than donor-matched lesional skin protein measurements.

## 5. Conclusions

Natural trimethylene and tetramethylene spacer motifs endow spermine and spermidine with a distinctive physiological physical-chemical profile: >94% basic-site protonation at pH 7.4, minimal acid-induced charge surge at pH 6.5, high aqueous surface electrostatic potential (0.396–0.445 a.u.), extended chain geometry (10.30–14.54 Å), dense per-nitrogen hydration (>3.0 H_2_O/N), and absence of intramolecular N···N self-folding. Synthetic C_2_ spacing in PEHA disrupts this register via Coulombic p*K*_a_ depression, lower hydration, and proton-sponge charge shifts, while naive unrestricted N···N distance metrics misclassify covalent C_2_ neighbor proximity as global chain folding. Across published cellular and in vivo systems, the biogenic cationic register aligns with selective macrophage IL-6/IL-1β translational restraint and post-translational suppression of JAK1–STAT transcriptional programs, operating within strict extracellular salt-screening and amine-oxidase toxicity boundaries relevant to stromal IL-1/IL-6/gp130 inflammatory circuits.

## Declarations

### Author Contributions

**Senyan Zhang:** Conceptualization, Methodology, Formal analysis, Validation, Biological interpretation, Writing – review & editing.

**Zilong Wu:** Conceptualization, Methodology, Formal analysis, Investigation, Visualization, Writing – original draft, Writing – review & editing.

### Data and Code Availability

All input tables, processed conformer and explicit-water molecular dynamics summaries, DFT surface potential summaries, exact permutation reanalysis outputs, and figure-generation scripts supporting this manuscript are included in the standalone reproducibility repository (`data/` and `scripts/`). Public transcriptomic datasets analyzed in this work are available from NCBI Gene Expression Omnibus under accessions `GSE218731` and `GSE222887`, and human single-cell consensus profiles are available from the Human Protein Atlas v23 (https://v23.proteinatlas.org/about/download , CC BY 4.0).

### Ethics Statement

No new human participants, clinical photographs, or animal experiments were enrolled or conducted in this study. All biological analyses use publicly archived, de-identified datasets and published peer-reviewed measurements.

### Competing Interests

Senyan Zhang and Zilong Wu are affiliated with Orion Biotech (New Zealand) and Sanjita (Beijing) Biotechnology Co., Ltd. (三极塔（北京）生物科技, Beijing, China), which have developed topical dermatological products targeting seborrheic dermatitis, severe dandruff, scalp scaling, and flaky skin conditions informed by the polyamine and cutaneous cytokine-regulation mechanisms investigated in this study. No commercial product samples, proprietary formulation compositions, or clinical product evaluations are included in the present manuscript.

### Funding

This research was supported internally by Orion Biotech (New Zealand) and Sanjita (Beijing) Biotechnology Co., Ltd. (三极塔(北京)生物科技).

## Notes

### Competing Interest Statement

Zilong Wu and Senyan Zhang are affiliated with Orion Biotech (New Zealand) and Sanjita (Beijing) Biotechnology Co., Ltd. (China)/三极塔（北京）生物科技, which have developed topical dermatological products targeting seborrheic dermatitis, severe dandruff, scalp scaling, and flaky skin conditions informed by the polyamine and cutaneous cytokine-regulation mechanisms investigated in this study. No commercial product samples, proprietary formulation compositions, or clinical product evaluations are included in the present manuscript. Neither the authors nor their institutions received any relevant third-party payments or services in the past 36 months.

